# Whole-cell RT&Tag uncovers intronic polyadenylated transcripts throughout the human transcriptome

**DOI:** 10.64898/2026.12.22.776254

**Authors:** Hatice S. Kaya-Okur, Nadiya Khyzha, Jorja G. Henikoff, Christine A. Codomo, Kami Ahmad, Steven Henikoff

**Author notes:** Present Address: Johns Hopkins All-Children’s Hospital, St Petersberg FL 33701.

## Abstract

Reverse Transcribe and Tagment (RT&Tag) is a proximity-based RNA profiling method that uses simultaneous reverse transcription and tagmentation for antibody-tethered transcript profiling in intact nuclei. Here, we show that without antibody-tethering, RT&Tag efficiently profiles ambient RNAs in whole cells. Using a single-step RT&Tag workflow, we find that whole-cell RT&Tag captures the 3-prime end of poly(A) mRNA molecules, with each fragment representing a single transcript. Whole-cell RT&Tag avoids cell lysis, RNA extraction and multiple enzymatic steps used in both traditional and modern streamlined RNA-seq methods, greatly reducing cell input numbers, and allowing for single-cell profiling and efficient processing of clinical samples. By separately amplifying the supernatant and bead-bound pellet fractions, we uncovered prematurely cleaved and polyadenylated (PCPA) transcripts. We show that PCPA is enriched in transcripts transiting through nuclear speckles and increases with decreasing gene expression, consistent with competition between splicing and polyadenylation that shapes the human transcriptome.

## Introduction

RNA sequencing (RNA-seq) is the most widely used method for measuring gene expression [1]. Today, most laboratories use protocols that are adopted by large consortium efforts, such as the ENCODE project, which catalogued transcription across many human cell types and tissues [2, 3]. In the traditional workflow, RNA is extracted, ribosomal RNA is depleted or poly(A) RNA is selected, and the RNA is fragmented, reverse-transcribed, converted to double-stranded cDNA, end-repaired, A-tailed and ligated to sequencing adapters. Reads are distributed along the full length of each transcript, making it possible to annotate transcript structure and to distinguish spliced isoforms. Methods developed to map alternatively polyadenylated isoforms established that the 3′ end can be captured on its own using an anchored oligo(dT) primer [4–7]. RNA 3’-end sequencing is especially efficient for quantification of gene expression by simply counting transcripts [8, 9], whereas full-length cDNA sequencing relies on high RNA integrity, leading to underrepresentation and bias when applied to degraded or clinically archived samples. For comparing expression levels across samples, 3′-end counts are more accurate and economical. However, library construction for these methods is a multistep procedure.

Tagmentation by Tn5 transposase has simplified DNA library preparation by fragmenting DNA and appending adapters in a single reaction [10–12], and was first applied to RNA-seq by tagmenting double-stranded cDNA after second-strand synthesis [11–13]. Subsequently, two groups reported that Tn5 tagments RNA/DNA hybrid duplexes directly on the RNA strand of the hybrid formed during reverse transcription [14, 15] and builds libraries from oligo(dT)-primed cDNA without second-strand synthesis. Although these methods were not designed as 3′ counting assays, they reduced library preparation to reverse transcription followed by one enzymatic step and so removed much of the remaining complexity from 3′ library construction. More recent methods [16, 17] have applied hybrid tagmentation for RNA 3’-end sequencing. However, in each case, the RNA is first released from the cell by lysis before it is converted to cDNA, making recovery challenging when material is limited.

Reverse transcription can instead be carried out inside permeabilized cells or nuclei, so that RNA is never purified, such as in combinatorial-indexing single-cell methods [18, 19]. We have previously described Reverse Transcribe and Tagment (RT&Tag), in which Tn5 tagments RNA/DNA hybrids formed *in situ* within intact nuclei bound to Concanavalin A-coated magnetic beads. RT&Tag uses an antibody-tethered Protein A-Tn5 transposase fusion protein to profile the 3′ end of RNAs associated with a chromatin-associated protein of interest [20]. We also used RT&Tag to profile RNAs within nuclear speckles, which when combined with pulse-labeling using the SLAM-seq (Thiol(SH)-Linked Alkylation for the Metabolic sequencing of RNA) approach, identified nuclear speckles as way stations where splicing of “difficult” transcripts is completed [21].

Here we describe repurposing of RT&Tag for whole-cell 3’-end mRNA sequencing, including for single-cell application. Whole-cell RT&Tag combines poly(A)-primed reverse transcription with direct tagmentation of the resulting hybrid in a single enzymatic reaction entirely within intact permeabilized cells to produce 3′-end libraries without RNA extraction. We have simplified the RT&Tag protocol by pre-annealing of the oligo(dT)/Adapter-B primer in digitonin permeabilization buffer to whole cells immobilized on magnetic beads. Untethered Adapter-A-loaded Tn5, reverse transcriptase and Mg^++^ are then added together for simultaneous *in situ* reverse transcription and tagmentation. By separately PCR amplifying supernatant and bead-bound pellet fractions we discovered that the pellet fraction is enriched for speckle RNAs, while both fractions show premature cleavage and polyadenylation (PCPA) in intronic regions, not detected in previous 3’-end RNA sequencing studies. We also found that RT&Tag of nuclei using an antibody to a nuclear speckle structural protein, was similarly enriched for prematurely polyadenylated transcripts, consistent with general mRNA quality control functions for these enigmatic nuclear bodies [21]. Importantly, PCPA was found to generally increase with decreasing gene expression levels. Our observations support recent models in which inherently heterogeneous RNA Polymerase II (Pol II) transcriptional elongation rates [22] modulate the competition between splicing and polyadenylation that shapes the human transcriptome [23–25].

## RESULTS

### Simplification of the RT&Tag protocol for *in situ* RNA-seq

Reverse Transcribe and Tagment (RT&Tag) was developed by our laboratory as an antibody-based *in situ* proximity labeling method that uses the CUT&Tag workflow to capture RNAs associated with a chromatin or nuclear body epitope [20]. A target-specific primary antibody is bound in intact nuclei, followed by a streptavidin-conjugated secondary antibody that binds to both a biotinylated oligo(dT) primer-adapter and protein A-Tn5. The oligo(dT) primes nearby polyadenylated RNAs for reverse transcription, generating RNA-cDNA hybrids, while the antibody-tethered Tn5 simultaneously tagments these hybrids so they can be amplified and sequenced. To control for non-specific oligo(dT) priming and reverse transcription of abundant polyadenylated RNAs, an IgG background reaction is performed in parallel. Tagmentation of ambient RNAs is apparently uniform, as strong genome-wide correlations are produced with multiple RNA-independent epitopes **(Fig. 1a; Supplementary Fig. 1a)**. This observation suggests that omitting the tether required for epitope targeting makes RT&Tag suitable for general transcriptome profiling, reducing the workflow to a single enzymatic step.

**Figure 1:**
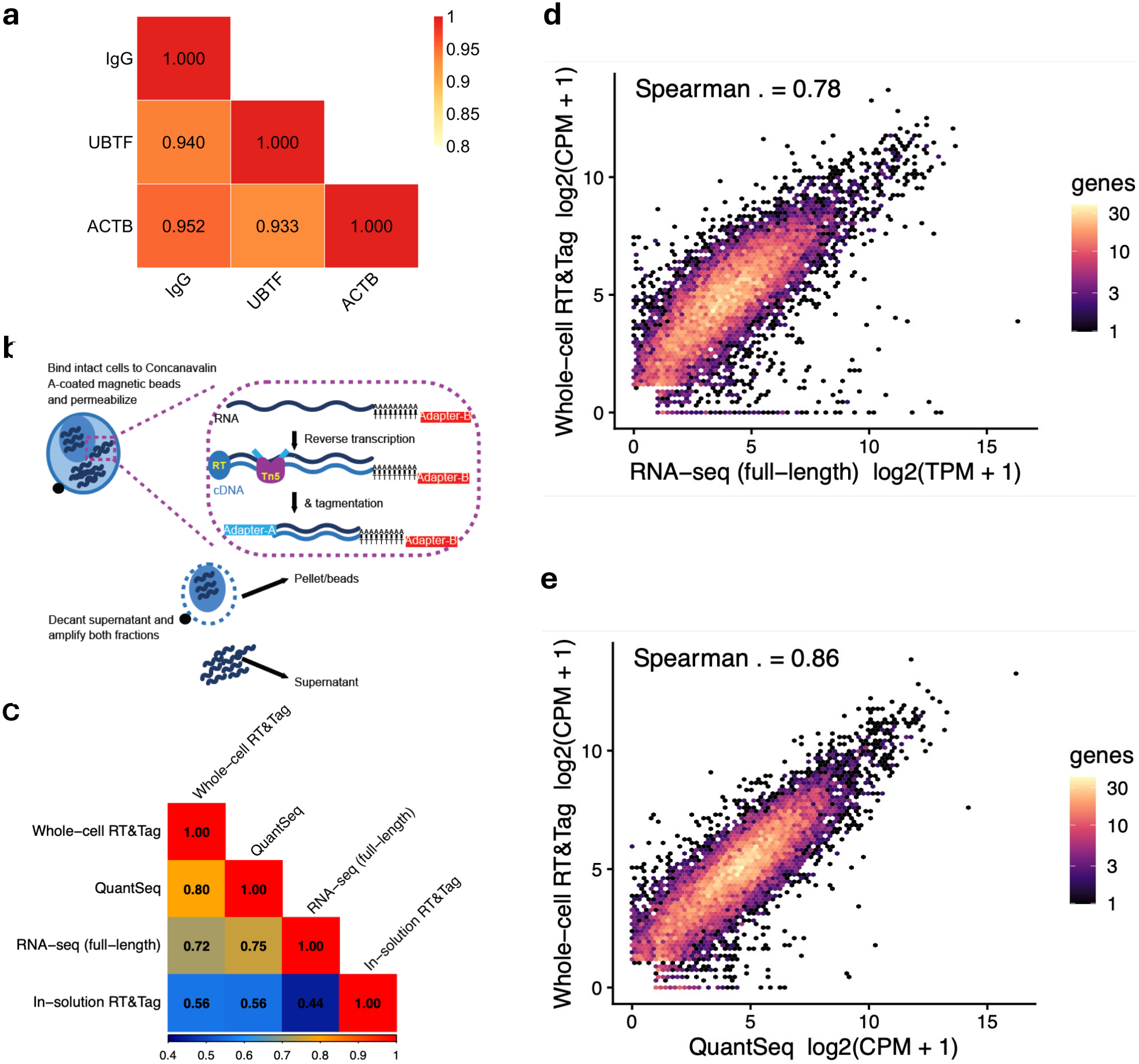
Whole-cell RT&Tag is utilized for *in situ* RNA-seq. **a**) Spearman correlation of gene-level expression between IgG RT&Tag, UBTF RT&Tag and ACTB RT&Tag, quantified as counts per million (CPM). Genes with >1 CPM in at least two of the three datasets were included (n=19,056). **b**) Whole-cell RT&Tag workflow. Whole cells are bound to Concanavalin A beads, permeabilized with a mild detergent (Digitonin) and incubated with OligodT-MED-B primers. Reverse transcription and tagmentation are carried out simultaneously, followed by separation of pellet and supernatant on the magnet. Both fractions are amplified for sequencing. **c.** Spearman correlation of gene-level expression between whole-cell RT&Tag (K562, supernatant fraction), QuantSeq (GSM3031441), full-length RNA-seq (GSM958731) and in-solution RT&Tag performed on purified K562 RNA [21] (GEO GSM8404071–GSM8404073, pooled). 3′-end libraries were quantified as counts per million (CPM); full-length RNA-seq was quantified as TPM to remove gene-length dependence. Genes with >1 CPM in at least two of the four datasets were included (n = 11,926). **d-e)** Gene-level comparison of whole-cell RT&Tag with full-length RNA-seq and QuantSeq for the same K562 libraries and gene set as in (c). Hexagonal bins are colored by gene density (log_10_ scale). Spearman ρ and the number of genes are indicated.

Eliminating the enzyme targeting step simplifies the protocol while retaining *in situ* conditions. Cells are bound to a magnetic solid phase (Concanavalin-A beads) for easy handling. Then, in a buffer that gently permeabilizes the cell membrane, cells are incubated with oligonucleotides that contain the first adapter for sequencing and an oligo(dT) sequence to hybridize to mRNA molecules. Bead-bound cells are magnetized and unbound oligos are removed. Next, the reverse transcription and tagmentation mix is added to the beads. This solution contains reverse transcriptase, Tn5 transposase loaded with oligonucleotides including the second adapter for sequencing, and an activating ion (Mg++) in a low-salt buffer for simultaneous reverse transcription and tagmentation **(Fig. 1b)**. The suspension is magnetized and the supernatant containing the RNA/cDNA hybrids is subjected to a paramagnetic particle-based clean-up step and amplified by PCR for high-throughput sequencing. Amplified libraries are single-end sequenced from the insert, which represents the RNA fragment adjacent to the 3-prime end of the mRNA molecule.

Whole-cell RT&Tag correlates well with ENCODE RNA-seq [3] and QuantSeq [26]. Both supernatant and bead-bound pellet fractions showed a strong correlation with publicly available RNA-seq datasets **(Fig. 1c; Supplementary Fig. 1b-d)**. However, when the workflow was performed in solution with purified RNA, the correlation was significantly weaker than when performed *in situ*. The technical superiority of the *in situ* approach is further evidenced by scatter plot analysis of gene signal intensities from the supernatant fraction, which confirms a robust correlation with both traditional RNA-seq and QuantSeq methods **(Fig. 1d-e)**.

### RT&Tag supernatant and pellet are enriched for different RNA populations

We expected that the supernatant would be enriched with soluble RNA molecules, while the remaining bead-bound pellet would be enriched with insoluble pre-mRNAs undergoing processing and with chromatin bound RNA. Therefore, after reverse transcription and tagmentation, we decanted the supernatant from the bead-bound cells on a magnet stand, then amplified and sequenced both fractions. For analysis, we aligned fragments to genomic regions displayed as pileups and scaled to the genome as normalized base-pair counts. For comparison, we included available QuantSeq and ENCODE RNA-seq datasets [3, 26], which are expected to be enriched at all exons and at the terminal exon, respectively. As expected, we found prominent cDNA fragment peaks in terminal exons for QuantSeq and in all exons for the ENCODE data **(Fig. 2a)**. For whole-cell RT&Tag, the supernatant cDNA fragments were strongly enriched in the terminal exon, whereas fragments extracted from the pellet were mostly present in weak intronic peaks **(Fig. 2b).**

**Figure 2:**
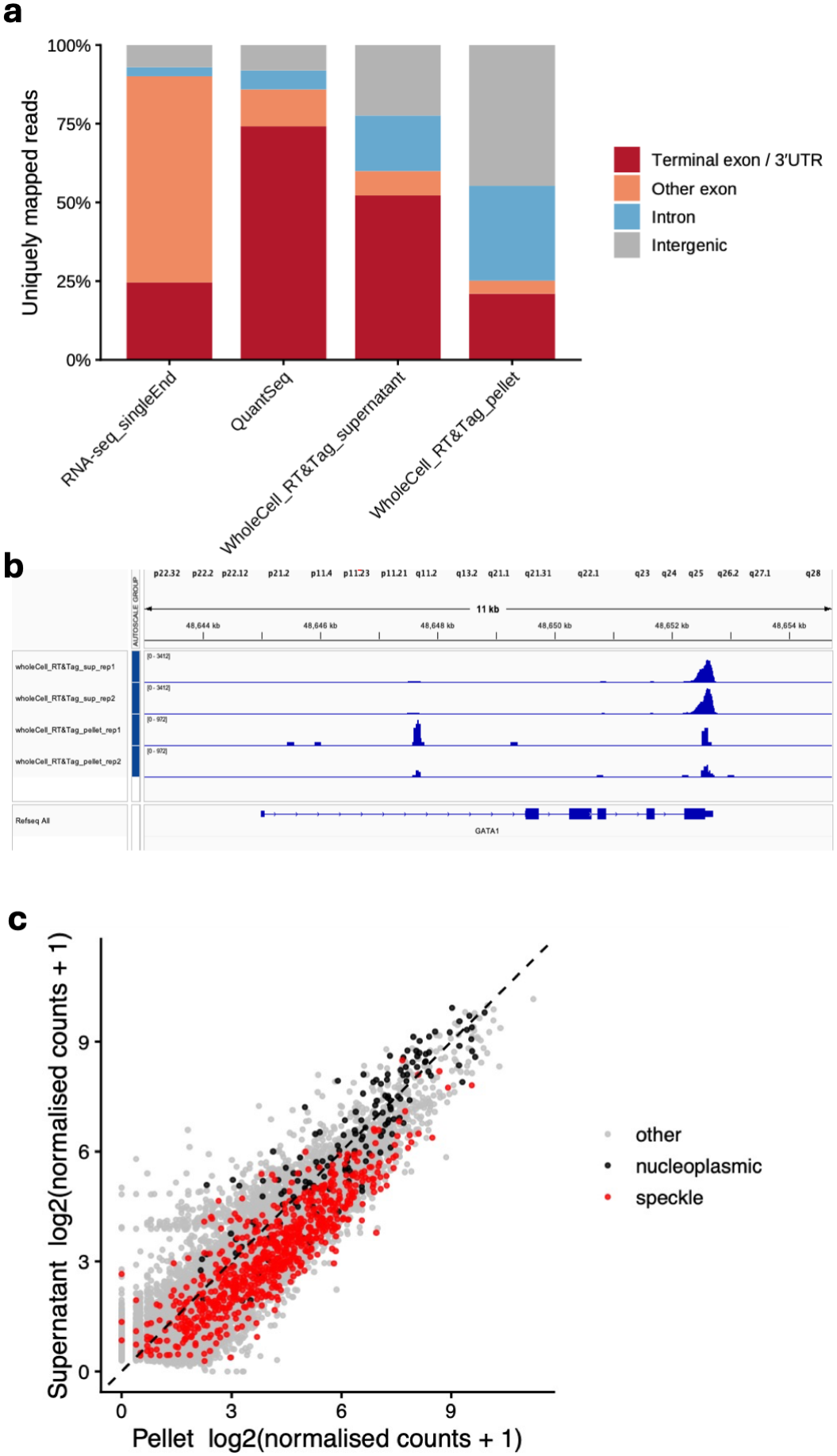
Supernatant and pellet fractions of whole-cell RT&Tag are enriched for different RNA species. **a)** Distribution of uniquely mapped reads across genomic features for whole-cell RT&Tag (supernatant and pellet), QuantSeq (GSM3031441) and full-length RNA-seq (GSM958731) in K562 cells. Reads were assigned hierarchically to terminal exon/3′UTR (last exon of any annotated transcript, annotated 3′UTRs, and up to 1 kb downstream of the gene 3′ end), other exon, intron, or intergenic, using strand-aware overlap of aligned blocks with the GRCh38 (iGenomes) annotation. Spliced reads were assigned by their aligned segments. **b)** Representative genome browser tracks of the GATA1 gene. Pellet features multiple weak peaks in introns. **c)** Whole-cell RT&Tag pellet versus supernatant fractions in K562 cells. Each point is a gene; axes show log_2_ DESeq2-normalised counts (+1) averaged across 3 paired replicates (treated with DMSO for 0h, 2h or 6 h). Genes are colored by their classification from SC35 versus IgG RT&Tag [21]: speckle-enriched (red, n = 673) and nucleoplasmic (SC35-depleted; black, n = 150). Dashed line represents y = x. 82 % of speckle-enriched transcripts fall below the diagonal (pellet-enriched), compared with 45 % of nucleoplasmic transcripts. Genes with fewer than 10 reads across all libraries were excluded.

We considered the possibility that intron-mapped fragments represent genomic DNA. By loading Tn5 transposase with only ME-A adapters, the RT&Tag protocol favors amplification of reverse-transcribed RNA over genomic DNA, since the complementary adapter is already present on the oligo(dT) primer used for reverse transcription [20]. Amplification of tagmented genomic DNA is less likely, as both of its ends carry the same adapter sequence; the resulting self-complementary ends fold back and anneal intramolecularly, suppressing exponential amplification [10, 27]. To confirm that RT&Tag libraries are generated from reverse-transcribed RNA rather than genomic DNA, we performed a control reaction omitting reverse transcriptase. As expected, no library was produced when reverse transcriptase was omitted from the reaction, with ∼100-fold fewer reads in the pellet than the background signal in standard RT&Tag libraries **(Supplementary Fig 2a-b).**

To obtain definitive evidence that the intron-mapped fragments enriched in the pellet derive from insoluble nuclear RNAs, we asked whether incompletely spliced RNAs present in nuclear speckles are enriched in the pellet. Nuclear speckles are classical nuclear bodies cytologically visible when stained with SC35 antibodies, and are known to fractionate with the chromatin pellet [28]. We have previously used RT&Tag to show that SC35-associated RNAs are incompletely processed [21]. Indeed, nuclear speckle transcripts are strongly enriched in the pellet (red dots in **Fig. 2c)** and non-speckle nucleoplasmic transcripts are enriched in the supernatant (black dots in **Fig. 2c)**. This demonstration that pellet RNAs mapping to intronic regions are enriched for insoluble transcripts undergoing processing within nuclear speckles further confirms that the pellet RNAs in intronic regions represent incompletely processed mRNA species.

### Whole-cell RT&Tag quantifies transcripts as 3-prime end counts

Because single-adapter-loaded Tn5 transposase tagments the RNA/cDNA hybrid generated by reverse transcription from the oligo(dT) primer-adapter, we expected whole-cell RT&Tag reads to be enriched at the transcription end site (TES) of expressed genes. Consistent with this expectation, whole-cell RT&Tag produced a strong signal at the terminal exon of genes, with minimal signal across the gene body **(Fig. 3a)**. We aligned RT&Tag data to 5’ and 3’ ends of all human gene regions as defined by their most upstream 5’ and most downstream 3’ ends. Signal intensity peaked at the 3’ ends, while remaining at baseline levels across gene bodies, similar to what is seen for Quant-seq, a 3’-mRNA method that uses total RNA as input **(Fig. 3b)**. In contrast, traditional RNA-seq methods provide relatively uniform coverage of exons), so that the dynamic range of whole-cell RT&Tag at 3’-exons is higher than that of conventional total RNA-seq based on normalized count density **(Fig. 3b)**.

**Figure 3:**
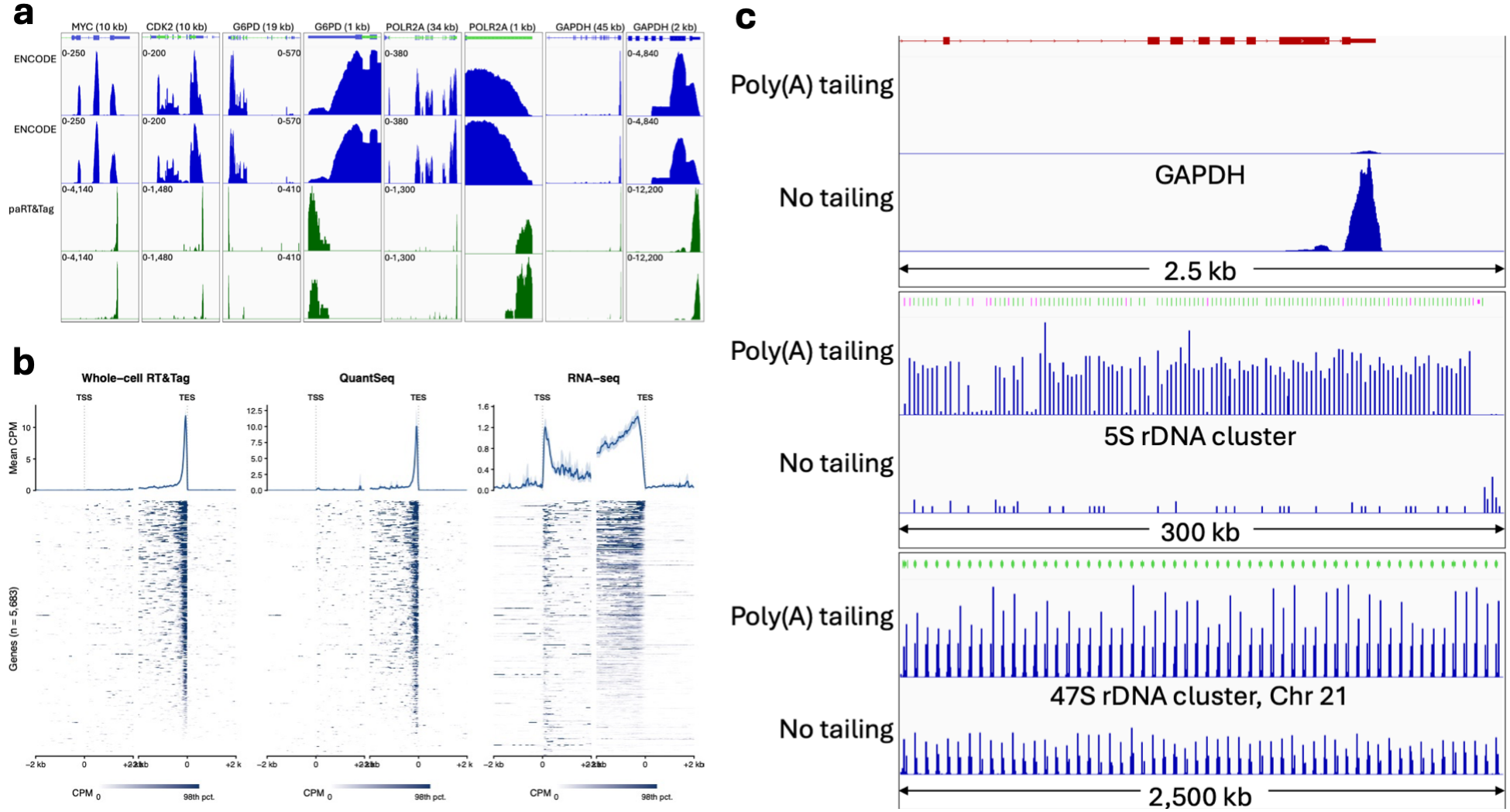
Whole-cell RT&Tag reads are enriched at the 3-prime ends of expressed genes. **a)** Genome tracks showing ENCODE full-length RNA-seq and whole-cell RT&Tag over MYC, CDK2, G6PD, POLR2A, and GAPDH genes. Whole-cell RT&Tag shows strong signal at the terminal exon of genes, with minimal signal across the gene body while full-length RNA-seq signal is over gene bodies. **b)** Metaplots (top) and heatmaps (bottom) of [5′-end / 3′-end] read coverage around the transcription start site (TSS) and transcription end site (TES) of annotated genes (±2 kb), for RNA-seq, QuantSeq and whole-cell RT&Tag supernatant. Metaplots show mean CPM coverage. In the heatmaps, each row is one gene, and genes are ordered by Whole−cell RT&Tag TES signal in every heatmap; color capped per library at its 98th percentile. RNA-seq signal is distributed across gene bodies, with broad signal near the TSS and a gradual decline toward the TES. Whole-cell RT&Tag supernatant signal and QuantSeq signal are sharply localized at the TES with little signal at the TSS, consistent with selective capture of transcript 3′ ends. **c)** Genome browser tracks comparing regular RT&Tag with polyadenylation RT&Tag (polyA-RT&Tag) in K562 cells. Cells were either processed directly with the regular RT&Tag protocol, which captures endogenously polyadenylated RNA, or first treated with poly(A) polymerase to add poly(A) tails to all RNA molecules, including non-polyadenylated RNA, and then processed with the regular RT&Tag protocol. In the polyA-RT&Tag samples, signal at polyadenylated genes is reduced relative to the regular protocol. Ribosomal RNA, which was previously undetected, is detected at high levels. Tracks are representative of two replicates.

Oligo(dT)-based library preparation methods fail to detect transcripts lacking a 3’ poly(A) tail, such as ribosomal RNAs, tRNAs, most classes of non-coding RNAs and replication-coupled histone RNAs. To capture of the total transcriptome, we enzymatically polyadenylated the RNA pool before oligo(dT) primer-adapter annealing, followed by our standard whole-cell RT&Tag protocol. In this way, we detected all RNA molecules, including 5S and 47S ribosomal RNAs (**Fig. 3c**).

### Whole-cell RT&Tag profiling of cryopreserved AML specimens

As whole-cell RT&Tag protocol does not require RNA extraction, we tested its potential use in clinical screens by using cells collected directly from cryopreserved Acute Myeloid Leukemia (AML) specimens. We performed gene count Spearman correlation analysis of 8 AML whole-cell RT&Tag datasets and observed correlations between 0.7 and 0.86 between different patient specimens, compared to correlations between 0.52 and 0.68 between AMLs and K562 Chronic Myeloid Leukemia or GM12878 lymphoblastoid cell lines [2] (**Fig. 4a-b).** We also aligned whole-cell RT&Tag data to the transcription start site (TSS) and the transcription end site (TES) of genes. Similar to our observations in cultured cells, signal intensity peaked at TES **(Fig. 4c)** regions, while remaining at low across TSS regions **(Fig. 4d)**.

**Figure 4:**
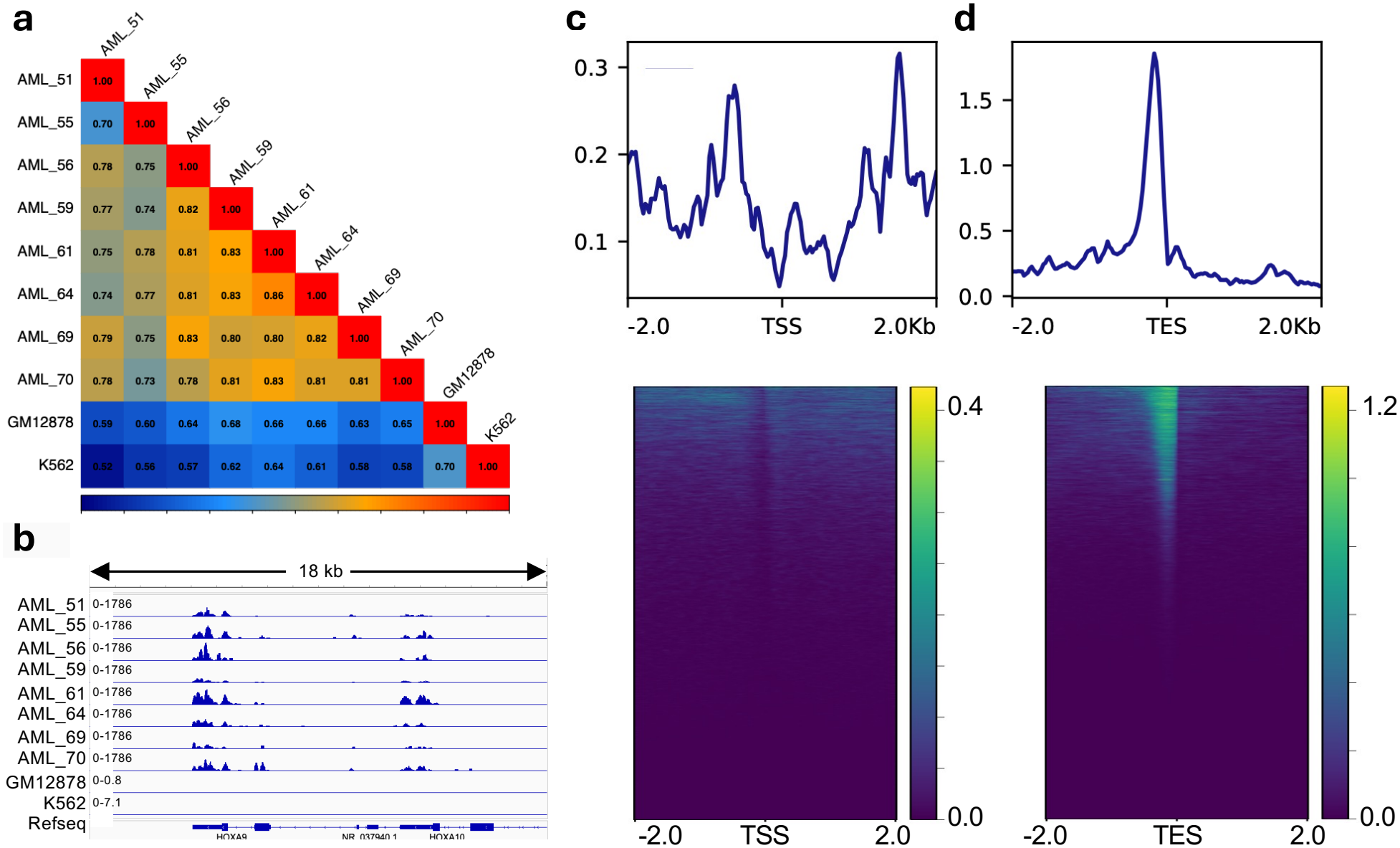
Application of whole-cell RT&Tag to cryopreserved AML specimens. **a)** Spearman correlation of gene-level expression between whole-cell RT&Tag (Eight AML samples, K562 and GM12878 supernatant fraction) samples. Libraries were quantified as counts per million (CPM). **b)** Metaplots (top) heatmaps (bottom) of read coverage around the transcription start site (TSS) and transcription end site (TES) of annotated genes (±2 kb), for whole-cell RT&Tag supernatant of a representative AML sample. Metaplots show mean normalized coverage. In the heatmaps, each row is one gene, and genes are ordered by decreasing signal. Signal is sharply localized at the TES with little signal at the TSS. **c)** Genome browser tracks showing whole-cell RT&Tag signal of eight AML samples, and K562 and GM12878 cell lines over HOXA9 and HOXA10 genes.

### Single Cell whole-cell RT&Tag

We tested the robustness and sensitivity of the whole-cell RT&Tag protocol by lowering cell numbers from 100,000 to 10,000 cells using GM12878 cells, which resulted in comparable profiles **(Supplementary Fig. 3)**. Encouraged by the robustness of whole-cell RT&Tag with low-input material, we performed proof-of-principle experiments for single-cell whole-cell RT&Tag by mixing K562 chronic myeloid leukemia and GM12878 lymphoblastoid cells using Takara ICELL8 nanowell system. We dispensed an equal number of K562 and GM12878 cells at a low concentration aiming for ∼1/3 of the ∼5,000 nanowells to have only one cell. We performed all reactions in the 72 x 72 nanowell array of the ICELL8, first dispensing cells into nanowells followed by automated imaging and single-cell identification so that reagents are added only to those nanowells with just a single cell. Cells were dispensed in a detergent-free buffer containing oligo(dT) primer-adapters. We then added the reverse transcription and tagmentation mix and incubated, followed by addition of barcoded primers with a unique combination for each nanowell for nanowell-PCR as was previously done for CUT&Tag on the ICELL8 [29]. The single-cell libraries were pooled and sequenced, yielding ∼1,200 barcodes of which ∼300 single cells passed quality control checks with 2607 median reads per cell and 786 median genes per cell. We used these reads for PCA and UMAP projection with Seurat, optimizing parameters to obtain a UMAP that cleanly separated two clusters (**Fig. 5a**). Coloring the cells based on marker genes that others have used to separate K562 and GM12878 cells, we found that single-cell whole-cell RT&Tag was successful in cleanly separating these two cell types. Pseudobulk tracks showed clean 3’-end peaks **(Fig. 5b)**.

**Figure 5:**
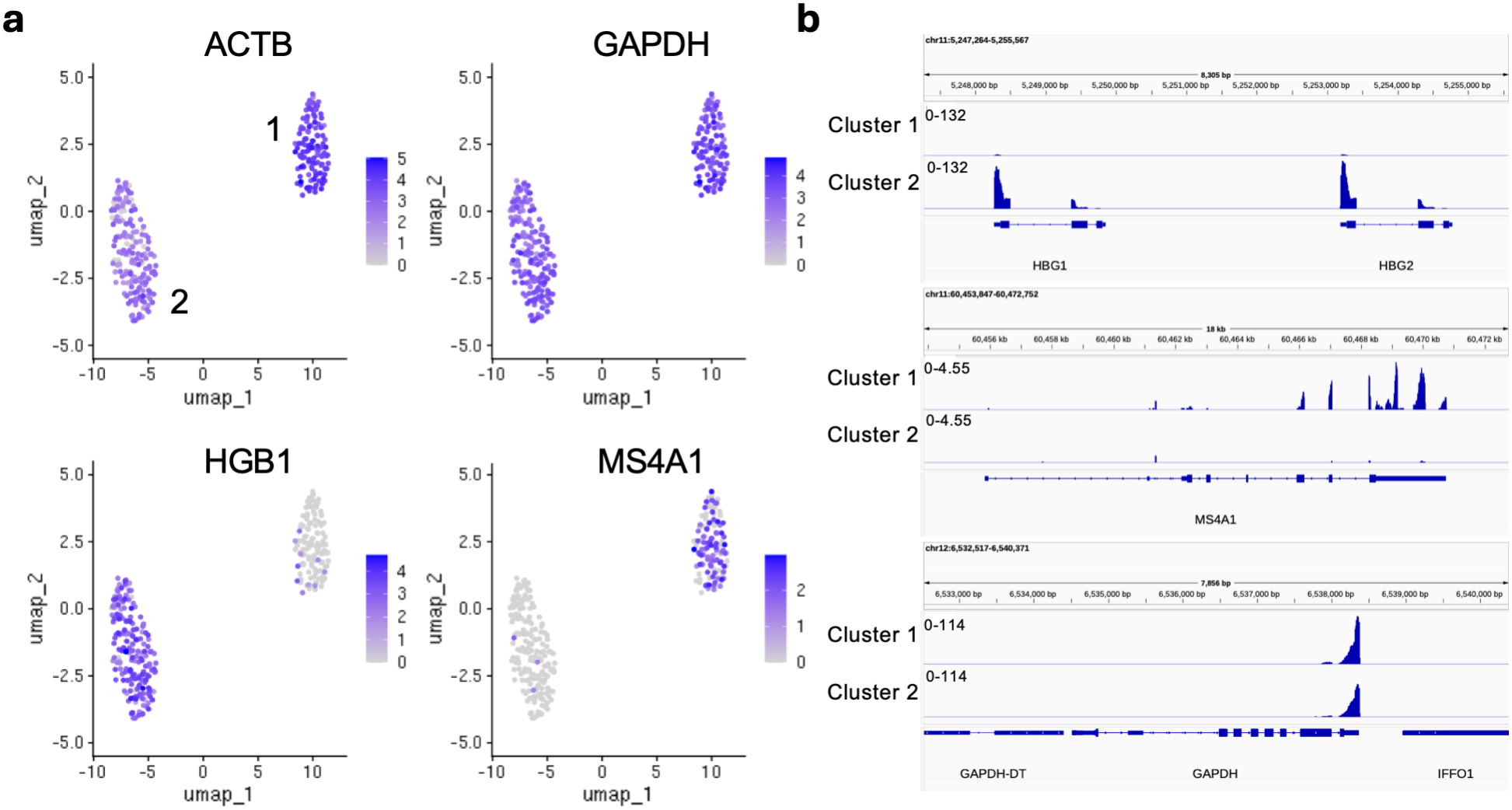
Application of whole-cell RT&Tag to single-cells. **a)** UMAP visualization of filtered single-cell whole-cell RT&Tag profiles from PCs 1-10. Two major cell populations [Cluster 1, n=182; Cluster 2, n=117], are resolved with representative marker genes showing cluster-specific expression consistent with K562 and GM12878 cell lines. HBG1 is highly expressed by K562 cells, MS4A1 is expressed by GM12878 cells and GAPDH and ACTB are expressed by both cell types. **b.** Genome browser tracks showing pseudo-bulk single-cell [Cluster 1, GM12878], and pseudo-bulk single-cell [Cluster 2, K562] profiles over marker genes.

### Measuring intronic polyadenylation in response to CDK12/13 inhibition

U1 snRNP suppresses PCPA through telescripting, a process whereby it recognizes cryptic polyadenylation signals and prevents premature transcription termination [30]. Because speckle-associated transcripts have weak 5′ splice sites (**Supplementary Fig. 4**), we suspected that reduced U1 recognition at these sites compromises telescripting, and that the speckle-associated intronic transcripts enriched in the pellet **(Fig. 2c)** represent examples of PCPA. To directly test this possibility, we incubated K562 and GM12878 cells with a drug that is known to increase PCPA, THZ531, which is a selective inhibitor of the CDK12 transcriptional kinase and its paralogue CDK13. CDK12 promotes productive RNA polymerase II (Pol II) elongation rate and processivity, a role that is especially critical for long, complex genes involved in homologous recombination, DNA repair, DNA replication, and cell-cycle regulation [31–34]. THZ531 induces Pol II stalling within gene bodies, leading to premature cleavage and polyadenylation (PCPA) [34], in line with the normal function of these kinases in suppressing intronic polyadenylation. Since each Pol II that stalls within an intron and releases a polyadenylated transcript would be a Pol II that fails to reach the 3’ end, there would be a loss of 3’-end signal with a concomitant gain in intronic signal. We reasoned that whole-cell RT&Tag could serve as an especially sensitive assay for detecting PCPA.

To test this interpretation, we treated K562 and GM12878 human cells with either the THZ531 inhibitor or with DMSO for 0 or 6 hours. Reads were assigned to annotated poly(A) sites from the PolyASite atlas [35] after removing likely internal-priming artifacts. In particular, we excluded annotated sites at genomic A-rich sequences lacking a polyadenylation signal motif. This conservative filter may also remove some genuine sites that use noncanonical signals. Because reads begin upstream of the cleavage position, we assigned them to sites within a window of about 300 bp. Internally primed reads within these windows may therefore still contribute to IPA estimates, and closely spaced sites cannot be resolved. For each gene, we compared usage of intronic poly(A) (IPA) sites with that of 3′UTR sites by calculating the ratio of reads at IPA sites over the sum of reads at IPA sites and 3′UTR sites. For K562 cells, 907 genes with sufficient coverage showed a significant change in IPA usage with THZ531 in at least one fraction (FDR < 0.05). We then created genome-wide intronic polyadenylation (IPA) site usage heatmaps. We observed that only samples treated with THZ531 for 6 hours showed increased IPA usage compared to control group **(Fig. 6a)**. We observed similar results with GM12878 cell line **(Supplementary Fig. 5a)**. Most significant changes were detected in the supernatant. Consistent with the lower yield of the pellet fraction, pellet coverage at IPA sites was frequently below our detection threshold **(Supplementary Fig. 5a-b)**.

**Figure 6:**
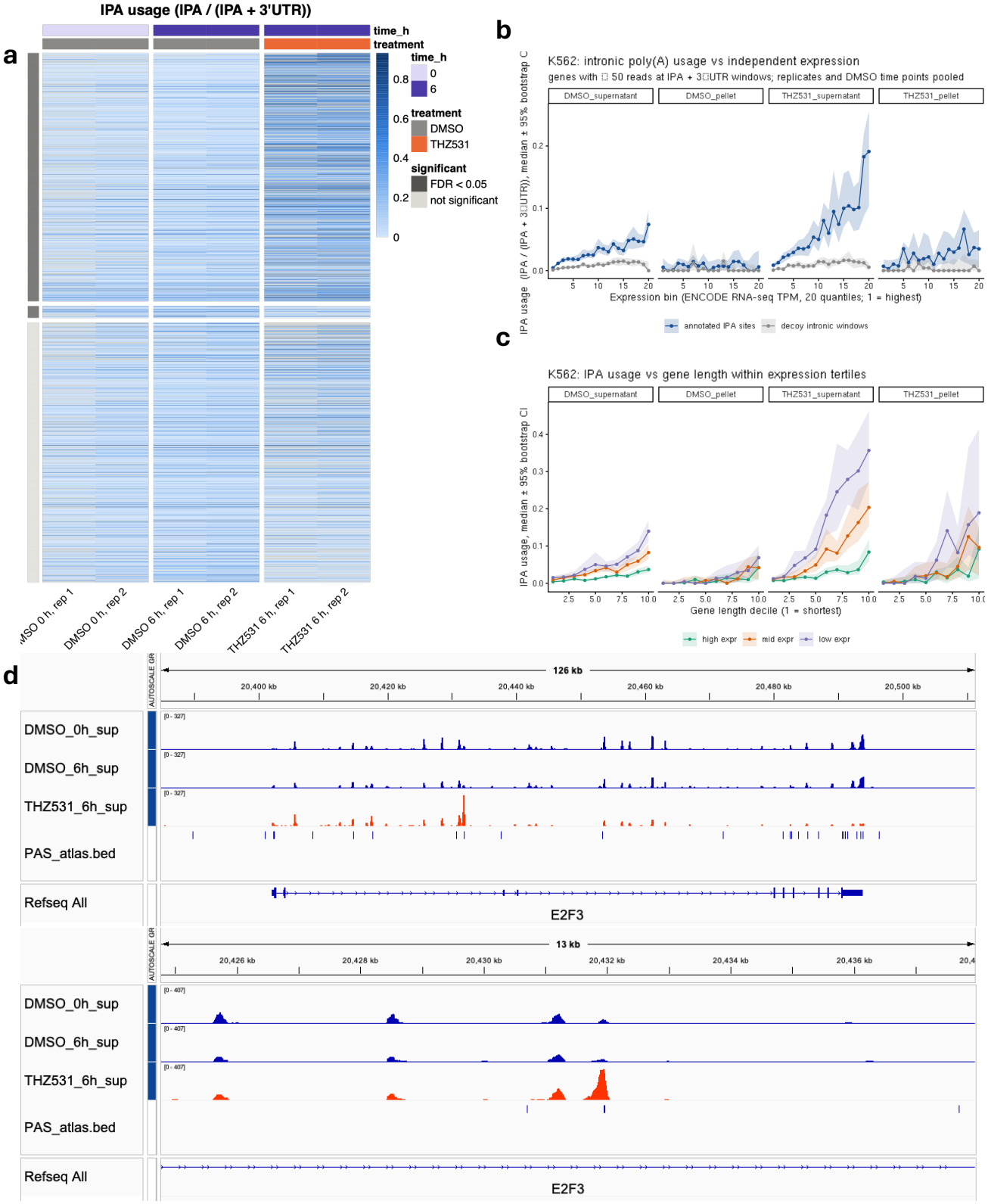
Detection of PCPA in CDK12-inhibited cells **a**) K562 cells were treated with DMSO or THZ531 for 6 h, with DMSO-treated cells collected at 0 h as a baseline (n = 2 replicates) and whole-cell RT&Tag was performed. Reads were assigned to annotated poly(A) sites from the PolyASite atlas after removing likely internal-priming artifacts. Out of 127082 total intronic sites, after filtering out sites which are A-riched and lacked a PAS hexamer, 66051 retained. For each gene, we compared usage of intronic poly(A) (IPA) sites with that of 3′UTR sites. Of 1954 genes with sufficient coverage, 907 showed a significant change in IPA usage with THZ531 in at least is supernatant or pellet fraction (FDR < 0.05). Figure represents the supernatant fraction. **b)** IPA usage per gene (IPA reads / (IPA + 3′UTR reads)) at filtered PolyASite-annotated sites, from replicates pooled per condition. Genes were ranked by independent ENCODE RNA-seq expression of the same cell line and split into 20 equal bins (1 = highest). Blue, annotated IPA sites; grey, size-matched decoy windows at random intronic positions ≥ 1 kb from any annotated poly(A) site, counted with the same filters. Points, median per bin; bands, 95 % bootstrap CI. Genes with ≥ 50 reads at IPA + 3′UTR windows for K562 cells. **c)** IPA usage as in (a). Genes were divided into expression tertiles (ENCODE RNA-seq; high, mid, low) and, within each, into gene-length deciles (1 = shortest). Points, median per decile; bands, 95 % bootstrap CI. DMSO (0 h and 6 h pooled) and THZ531 (6 h), pellet and supernatant fractions. **d)** Genome browser tracks showing increased signal at an annotated PAS (blue arrow) in response to THZ531 treatment at 6h while the signal at the terminal exon is diminished (black arrow) at the E2F3 gene.

As an independent expression reference, genes were ranked by ENCODE RNA-seq of the same cell line. As a control for signal unrelated to polyadenylation, we repeated the analysis on size-matched decoy windows placed at random intronic positions in the same genes, at least 1 kb from any annotated poly(A) site, with identical filters. In the supernatant fraction of untreated cells, IPA usage increased steadily as expression decreased, from below 1% in the most highly expressed genes to 5-7% in the least expressed, whereas decoy windows remained near 1-2% across the entire range **(Fig. 6b)**. The same pattern was observed in GM12878 cells **(Supplementary Fig. 5c)**.

IPA usage also rose with gene length within every expression tertile, and expression tertiles remained separated across the full range of gene lengths **(Fig. 6c)**. THZ531 treatment increased IPA usage in a strongly expression-dependent manner (**Supplementary Fig. 6**). After 6 h of THZ531, IPA usage in weakly expressed genes rose to ∼20 % in K562 and ∼15 % in GM12878 supernatant, while highly expressed genes changed little. The effect was largest in genes that were both long and weakly expressed **(Fig. 6c-d; Supplementary Fig. 5d)**. THZ531 reduced 3′-end signal across many genes, as 3,670 genes passed the coverage threshold after treatment compared with 5,048 genes in DMSO treatment.

## DISCUSSION

Although 3’-end poly(A) RNA-seq methods have been available for years, standard workflows still rely on commercial kits that require RNA extraction and multiple enzymatic steps, despite transcript counts being the primary metric of interest for many researchers. Whole-cell RT&Tag offers a simpler alternative: With no RNA isolation and a single enzymatic step in the basic protocol, the path from harvested cells to PCR is short, and the method is performed *in situ* in permeabilized cells. Nevertheless, we observed high Spearman correlations between whole-cell RT&Tag and both ENCODE (0.89) and Quant-seq (0.91) for K562 cells (**Fig. 1c-d**). As expected for oligo(dT)-primed capture, signal was sharply enriched just upstream of transcript end sites, with no enrichment at transcription start sites (**Fig. 3c**).

Because whole-cell RT&Tag is performed *in situ*, it also retains information about where RNA resides in the cell, unlike extraction-free methods that lyse cells before capture [17, 36, 37]. Although separation between the pellet and supernatant is incomplete, and the pellet yields fewer reads, they gave reproducibly distinct profiles. Pellet transcripts were more often intronic (**Fig. 2b**), and were strongly enriched for speckle-associated transcripts, whereas nucleoplasmic transcripts were enriched in the supernatant (**Fig. 2c**).

The association of intronic polyadenylation with nuclear speckles has mechanistic implications. Previously, we used SLAM-RT&Tag to show that nuclear speckles are sites for completion of splicing of transcripts detained in the nucleus [21], and here we show that these transcripts are not freely diffusing but rather are retained in the insoluble pellet with chromatin. It has been proposed that speckles are nucleated on nascent transcripts to form cytologically visible condensates for efficient splicing [38], and our finding that they are insoluble, unlike nucleoplasmic transcripts, provides supporting *in vivo* evidence for that model.

The simplicity of the whole-cell RT&Tag workflow makes it well-suited to high-throughput applications, and we have shown that it can be applied to cryopreserved patient AML samples (**Fig. 4**). The protocol’s minimal handling requirements also lends itself to automation and to genetic or pharmacological screens. Further extensions are possible, such as capture of non-polyadenylated RNA by adding an enzymatic poly(A) tailing step (**Fig. 3d**) or by priming with random hexamers. As cells are maintained intact, whole-cell RT&Tag should be adaptable to most single-cell platforms, to formalin-fixed paraffin-embedded tissues, and to spatial applications.

## METHODS

### Cell Lines

K562 cells were cultured in Iscove’s Modified Dulbecco’s Medium (IMDM; ATCC, 30-2005) supplemented with 10% fetal bovine serum (FBS; Cytiva, SH30070.03). GM12878 cells were maintained in RPMI-1640 medium supplemented with 15% FBS (Cytiva, SH30070.03). All cultures were maintained at 37°C in a humidified atmosphere with 5% CO2. Cells were subcultured every 2–3 days while maintaining sub-confluent conditions. Cell density and viability were determined using a Vi-CELL BLU cell viability analyzer (Beckman Coulter).

### Whole-cell RT&Tag

Mammalian cells were collected, counted and centrifuged at 500g for 4 minutes at room temperature. The supernatant was discarded and cells were resuspended in detergent free wash buffer with RNase inhibitors (20 mM HEPES [pH 7.5], 150 mM NaCl, 0.5 mM spermidine, Roche Complete Protease Inhibitor Cocktail (Sigma-Aldrich, 5056489001), 2 mM EDTA, and 1 U/μL RNasin Ribonuclease Inhibitor (Promega, N2515). For each reaction, typically 100,000 mammalian cells were bound to 2 μL of Concanavalin A (ConA) beads (Bangs Laboratories BP531) by incubating cells with activated beads for 15 minutes at room temperature. Supernatants were removed and cells were incubated with oligo(dT)-ME-B (0.3 μM in Wash Buffer with 0.02% Digitonin and RNase inhibitors) for 30 minutesat room temperature. The supernatant was removed, and reverse transcription and tagmentation were performed simultaneously by resuspending cells in Reverse Transcription and Tagmentation master mix (1x Maxima RT Buffer, 0.5 mM dNTPs, 10 U/μL Maxima H Minus Reverse Transcriptase, 5.5 μM of ME-A loaded Tn5 (Epicypher) or ME-A loaded pAG-Tn5 (Epicypher 15-1025), 5 mM MgCl_2_, and 1 U/μL RNasin Ribonuclease Inhibitor; EP0752) and incubation at 37°C for 2h. Following incubation, samples were placed on a magnetic separator at room temperature. The supernatant was collected and transferred to a new tube, while the magnetically retained fraction served as the pellet. Both fractions were subsequently processed independently.

### Supernatant library preparation

For general 3’-RNA profiling the supernatant is preferred. Specifically, 2 μL of 1% SDS was added to 20 μL of the supernatant (yielding a final concentration of 0.1% SDS) and incubated at 58°C for 30 minutes. The resulting reactions were purified using a 1x concentration of HighPrep PCR Cleanup System beads (MagBio AC-60500). Next, 20 μL of the purified sample was combined with 2 μL of barcoded i5 and i7 primers (10 μM each) and 25 μL of NEBNext High-Fidelity PCR Master Mix (NEB M0541L). Amplification was performed in a thermal cycler equipped with a heated lid using the following cycling parameters: an initial incubation at 58 °C for 5 min, 72 °C for 5 min, and 98 °C for 30 s; followed by 14 or 15 cycles of 98°C for 10 s and 60°C for 15 s; with a final extension at 72°C for 1 minutesand a hold at 8°C. The amplified sequencing libraries were purified using 0.8x HighPrep PCR Cleanup System beads, and final library concentrations were quantified using an Agilent TapeStation system.

### Pellet library preparation

Pellets were washed once with 0.05% Triton-X 10mM TAPS, resuspended in 5 μL of release buffer (10 mM TAPS pH8.5 with 0.1% SDS and 0.012U Thermolabile protease K (NEB P8111)), and incubated for 45 minutesat 37°C followed by 30 minutesat 58°C. The SDS was quenched by adding 15 μL of 0.67% Triton X-100 to each tube, and 20 μL of the purified sample was mixed with barcoded primers and PCR Master Mix and used for PCR to generate libraries as described for supernatants.

### Sequencing and Data Processing

Single-end 100 base pair sequencing was performed on the Illumina NextSeq 2000, NovaSeq X or MiSeq machines. For whole-cell RT&Tag libraries, raw FASTQ reads were trimmed and filtered using Cutadapt. cutadapt \ -j 8 \ -q 20 \ -m 20 \ -O 10 \ -g "nextera=CTGTCTCTTATA" \ -a "polyA=A20" \ -a "polyT=T20" \ -a "polyG=G20" \ -o sample.trimmed.fastq.gz \ sample.raw.fastq.gz. Briefly, adapter and homopolymer contamination were removed by specifying a minimum overlap of 10 bp (-O 10). Specifically, reads were trimmed for Nextera adapter sequences (CTGTCTCTTATA), as well as poly(A), poly(T), and poly(G) homopolymer tails (each defined as 20 consecutive nucleotides). Low-quality bases were trimmed using a Phred quality score threshold of 20 (-q 20). Finally, reads shorter than 20 bp after trimming were discarded (-m 20). For alignments, we used nf-core with the following paramters: nextflow run nf-core/rnaseq -r 3.23.0 \ -profile singularity \ --input samplesheet.csv \ --outdir quantseq_nfcore_3_23_trimmed \ --genome GRCh38 \ --aligner star_salmon \ --skip_trimming \ --strandedness forward \ -resume. For the public datasets available on GEO, the following parameters for nf-core were used for processing fastq data: nextflow run nf-core/rnaseq -r 3.14.0 \ --input samplesheet.csv \ --outdir star_salmon \ --genome GRCh38 \ --aligner star_salmon \ -profile singularity

### THZ531 treatment

Suspensions of ∼100,000 K562 and GM12878 cells were treated with 400 nM THZ531(MedChem Express, HY-103618-1mg) or DMSO for 6 hours. At the end of the treatment, cells were collected and centrifuged at 500g for 4 minutes. Media was removed and cells were immediately used for whole-cell RT&Tag. Following the reverse transcription and tagmentation reaction, supernatant and pellet fractions were separated on a magnet stand. The pellet fraction was washed once with 0.05% Triton-X 10mM TAPS. Both fractions were used for library preparation as described above.

### Single-cell RT&Tag

K562 and GM12878 cells were cultured in growth phase. Hoechst 33342 trihydrochloride trihydrate (Thermo Fisher, H1399) was added to culture at 1 µg/mL to label DNA for downstream imaging. Briefly, per 1 ml of cell culture, 10 µl of 100 µg/mL stock was mixed with the culture media and cells were kept in the incubator (37°C, 5% CO_2_) for an additional 15 minutes. Cells were collected and centrifuged at 500g for 4 minutes. Media was removed and cells were resuspended in double volume of PBS and counted. For each cell line, 100,000 cells were collected and centrifuged at 500g for 4 minutes at room temperature. Supernatant was discarded and cells were resuspended in 400 µL of detergent free wash buffer with RNase inhibitors (20 mM HEPES [pH 7.5], 150 mM NaCl, 0.5 mM spermidine, Roche Complete Protease Inhibitor Cocktail (Sigma-Aldrich, 5056489001), 2 mM EDTA, and 1 U/μL RNasin Ribonuclease Inhibitor (Promega, N2515)). Cells were further diluted and 12.5 µM of oligo dT primers (IDT) were added to cells to achieve 40 cells per µL in detergent-free wash buffer with 325 nM oligo dT and 1 U/μL RNasin. Cells were immediately dispensed to 350 nL ICELL8 chips as 35 nL cell dispenses following the manufacturer’s protocol (dispense 1). The chip was imaged to identify single cell coordinates, and a filter file was generated to guide subsequent reagent dispensing exclusively to wells containing single cells. 35 nL of RT&Tag Rxn Buffer was added to selected wells (dispense 2) and the chip was incubated at 37°C for 2 hours. 35 nL of 0.3% SDS was dispensed to selected wells (dispense 3) and the chip was incubated at 58°C for 30 minutes. To quench SDS, 35 nL of 3.3% TritonX-100 was added to selected wells (dispense 4) followed by the addition of 72 barcoded i5 (dispense 5) and 72 barcoded i7 primers (dispense 6) as 35 nL per well at 10 µM. Finally, the PCR mixed was added as 50 nL of 5X KAPA Hifi Buffer (dispense 7) and 35 ul of PCR mix (dispense 8). On-chip PCR was performed as follows: 58 °C for 5 minutes, 72 °C for 10 minutes and 98 °C for 45 seconds followed by 14 cycles of 15 seconds at 98 °C, 15 seconds at 60 °C, and 10 seconds at 72 °C, with a final extension at 72 °C for 2 minutes. PCR products were collected by centrifugation at ∼2250×g for 20 minutes using the supplied collection kit and purified with paramagnetic beads at 0.8:1 ratio. If adapter contamination persists, we recommend another round of paramagnetic bead clean up.

### DATASETS from GEO

**GSM3031441** (SRR6809378): K562_wt_QuantSeq: K562_wt_bulk [26]

**GSM958731** (SRR521468): K562_RNAseq_singleEnd: Caltech_RnaSeq_K562_1x75D [3] **GSM2072362** (SRR3192408) RNA-seq from K562 (ENCLB055ZZZ); Homo sapiens; RNA-Seq; **GSM2072350** (SRR3192657) RNA-seq from GM12878 (ENCLB038ZZZ); Homo sapiens; RNA-Seq [39] **GSM8398401-8, GSM8404071-3** RT&Tag [21]

## Competing interests

H.K.-O., N.K, K.A. and S.H. have submitted patent applications on related work. The other authors declare no competing interests.

---

**Supplementary Figure 1:**
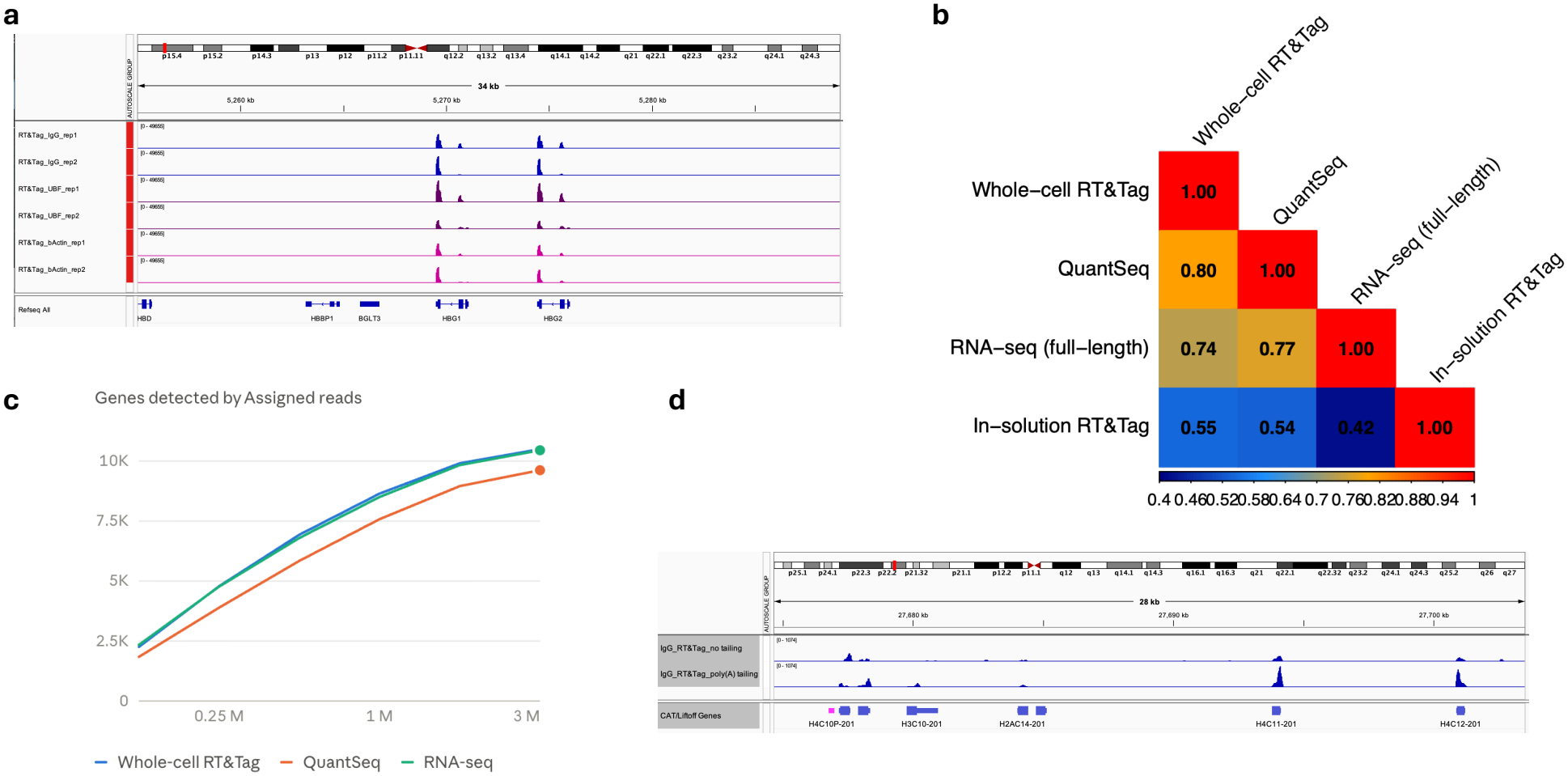
**a)** Genome brower tracks showing similar coverage of RT&Tag targeting different epitopes. **b)** Depth-matched Sperman correlation. **c)** Depth-matched gene detection with ≥10 reads vs depth for RNA-seq, QuantSeq and whole-cell RT&Tag samples in Fig 1c. **d)** Genome browser tracks showing regular RT&Tag and poly(A) tailed RT&Tag profiles over a Histone genes cluster region.

**Supplementary Figure 2.**
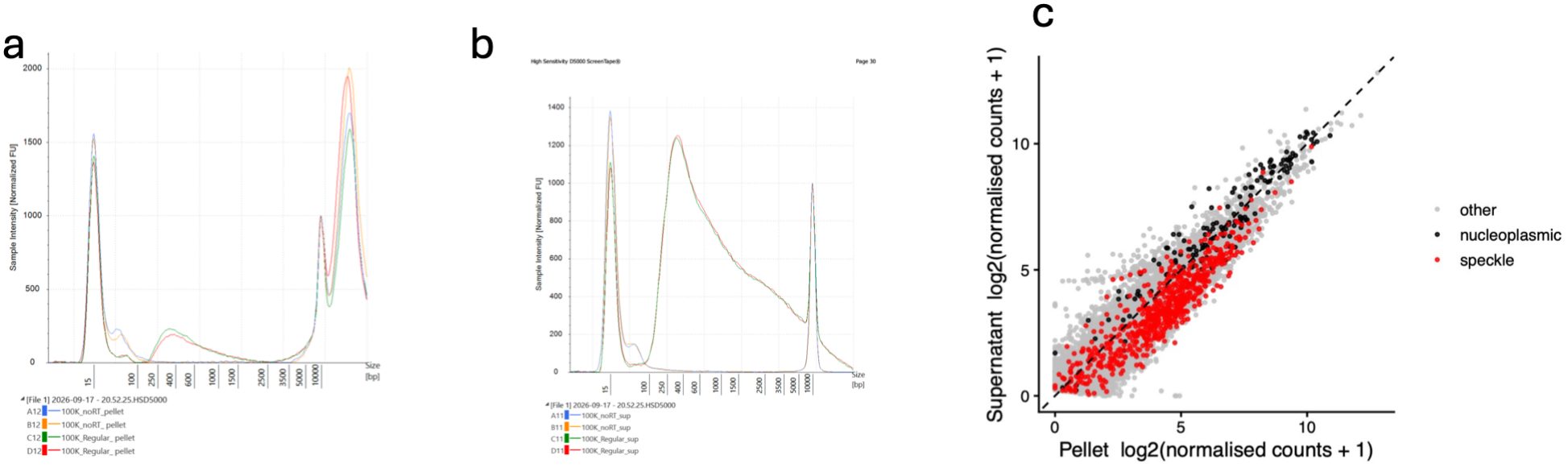
: a-b) TapeStation Library quantification between regular whole-cell RT&Tag and no Reverse Transcriptase RT&Tag control (no RT) for both pellet and supernatant fractions. **c)** Whole-cell RT&Tag pellet versus supernatant fractions in GM12878 cells. Each point is a gene; axes show log2 DESeq2-normalised counts (+1) averaged across 3 paired replicates. Genes are colored by their classification from SC35 versus IgG RT&Tag.

**Supplementary Figure 3:**
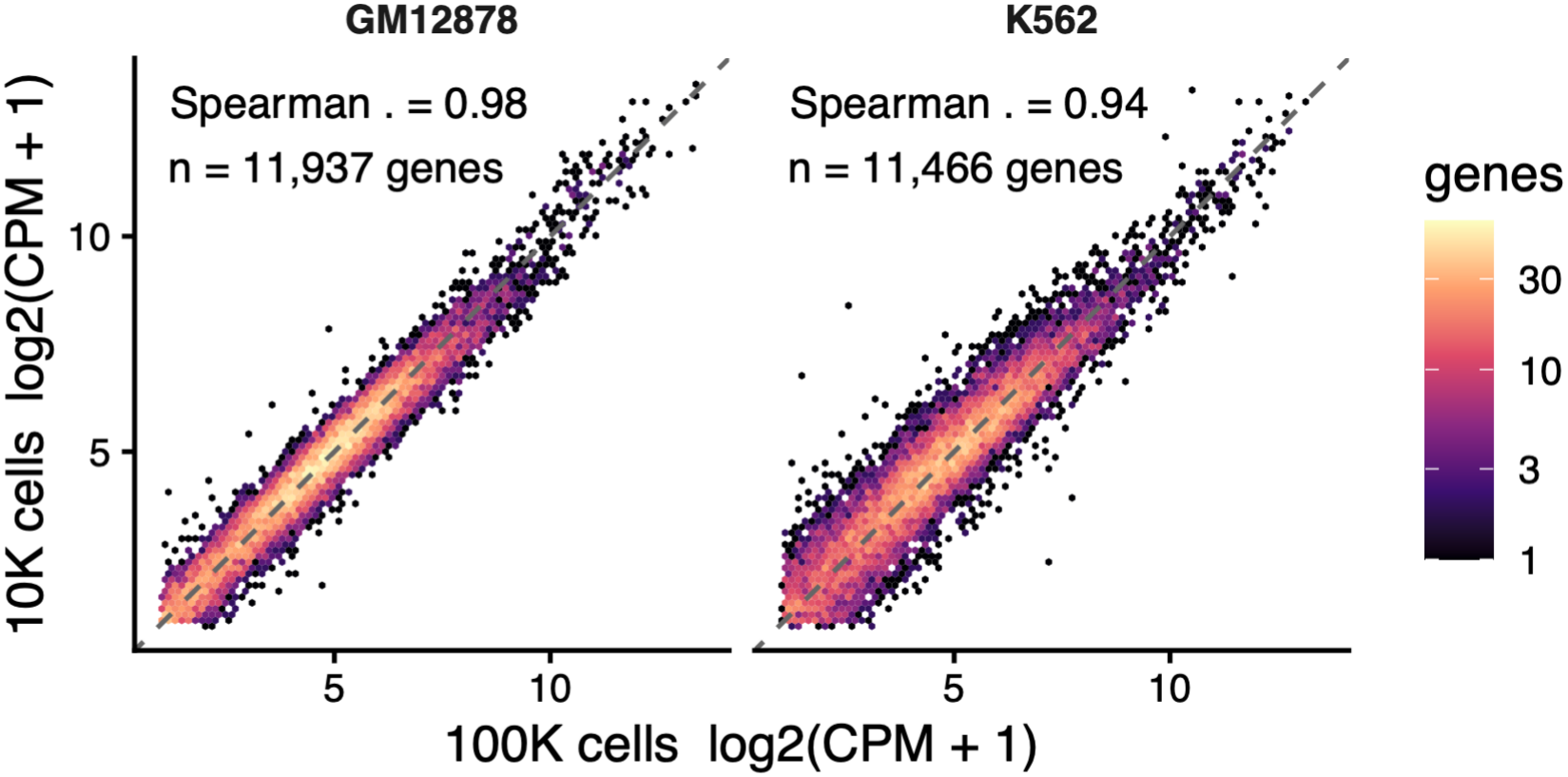
Whole-cell RT&Tag 10K cells vs 100K cells, Spearman correlation for K562 and GM12878 cells.

**Supplementary Figure 4:**
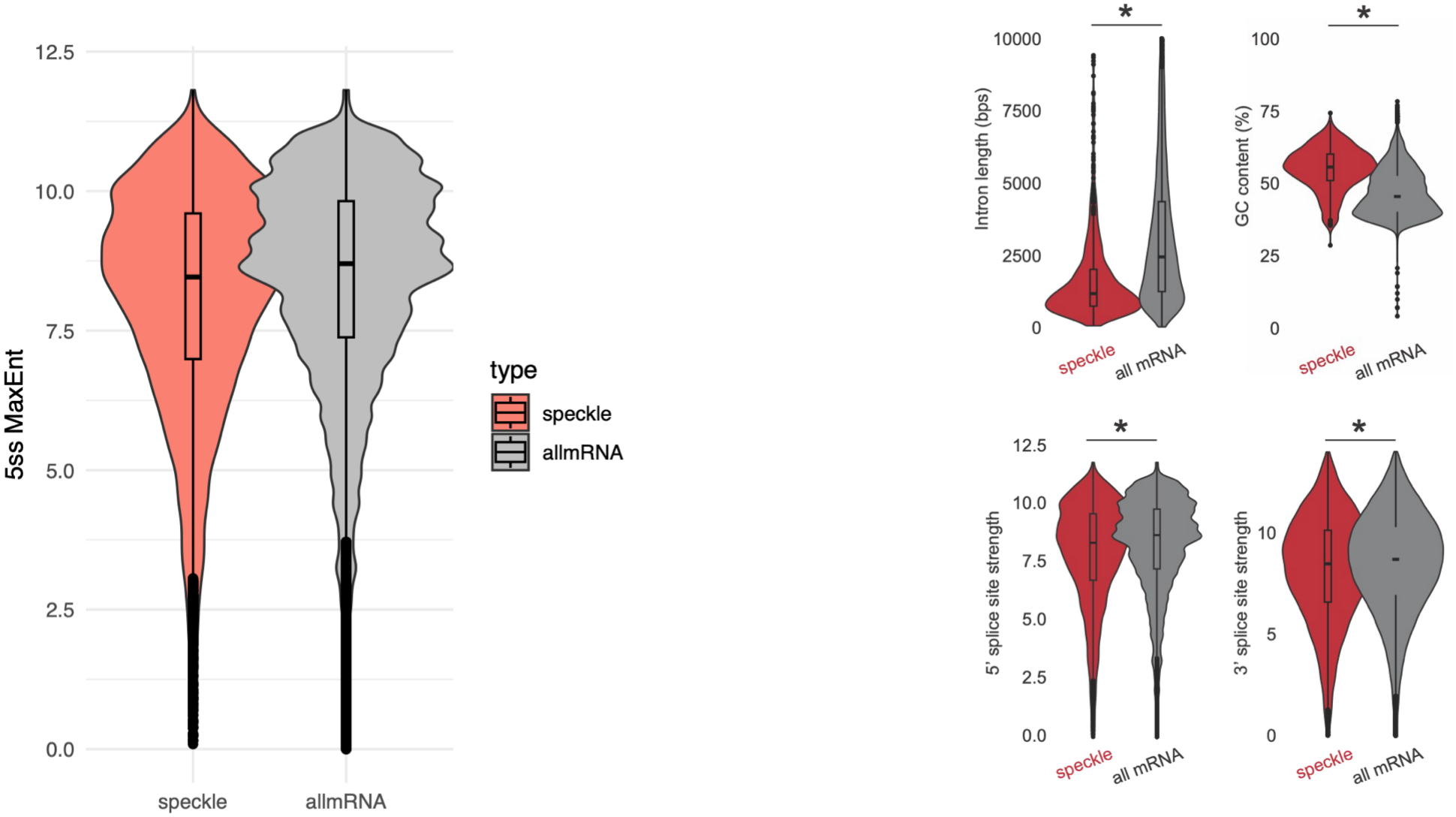
Log-ratios of 3’-exon to total intron RT&Tag signal. a) Quant-seq 3’-end sequencing data from Krajewska et al. 2019 showing replicate pairs for IMR-32 cells incubated with DMSO (left), THZ531 for 2 hr (middle) or 6 hr (right). b) Same as (a) for RT&Tag DMSO incubation of GM12878 (left), and K562 (middle) cells showing replicate triplets, and for SCE35 RT&Tag merged replicate pairs from Khyzha et al. 2025. See Figure 7 for a description of the scatterplots.

**Supplementary Figure 5.**
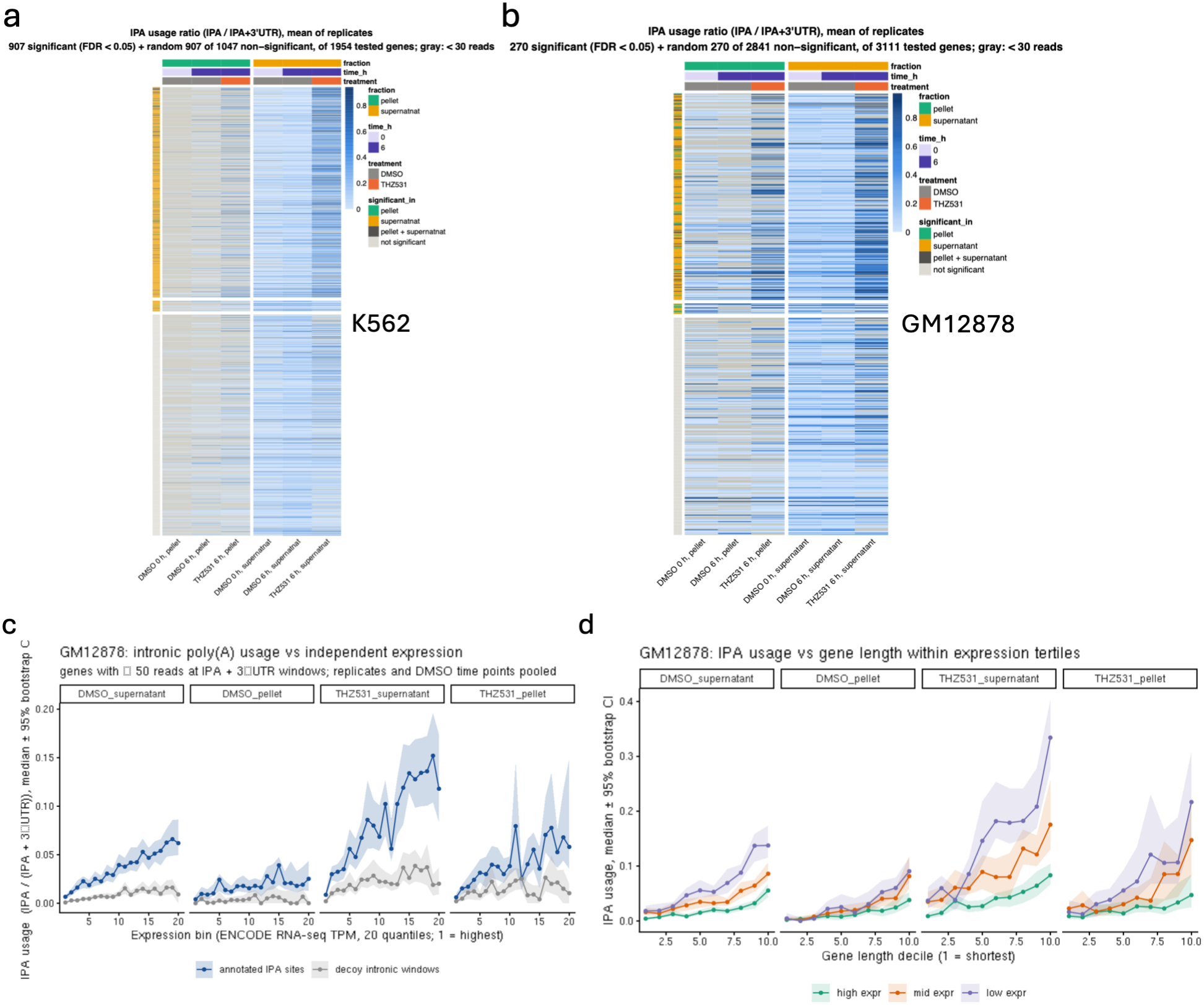
: Detection of PCPA in CDK12-inhibited cells. **a.** K562 cells were treated with DMSO or THZ531 for 6 h, with DMSO-treated cells collected at 0 h as a baseline (n = 2 replicates) and whole-cell RT&Tag was performed. For each sample, pellet and supernatant fractions were sequenced. Reads were assigned to annotated poly(A) sites from the PolyASite atlas after removing likely internal-priming artifacts. Out of 127,082 total intronic sites, after filtering out sites which are A-riched and lacked a PAS hexamer, 66,051 retained. For each gene, we compared usage of intronic poly(A) (IPA) sites with that of 3′UTR sites. Of 1954 genes with sufficient coverage, 907 showed a significant change in IPA usage with THZ531 in at least is supernatant or pellet fraction (FDR < 0.05). **b.** Same as (a) except for GM12878 cells. Of 3111 genes with sufficient coverage, 270 showed a significant change in IPA usage with THZ531 in at least is supernatant or pellet fraction (FDR < 0.05). **c)** IPA usage per gene (IPA reads / (IPA + 3′UTR reads)) at filtered PolyASite-annotated sites, from replicates pooled per condition. Genes were ranked by independent ENCODE RNA-seq expression of the same cell line and split into 20 equal bins (1 = highest). Blue, annotated IPA sites; grey, size-matched decoy windows at random intronic positions ≥ 1 kb from any annotated poly(A) site, counted with the same filters. Points, median per bin; bands, 95 % bootstrap CI. Genes with ≥ 50 reads at IPA + 3′UTR windows for K562 cells. **d)** IPA usage as in (a).

**Supplementary Figure 6.**
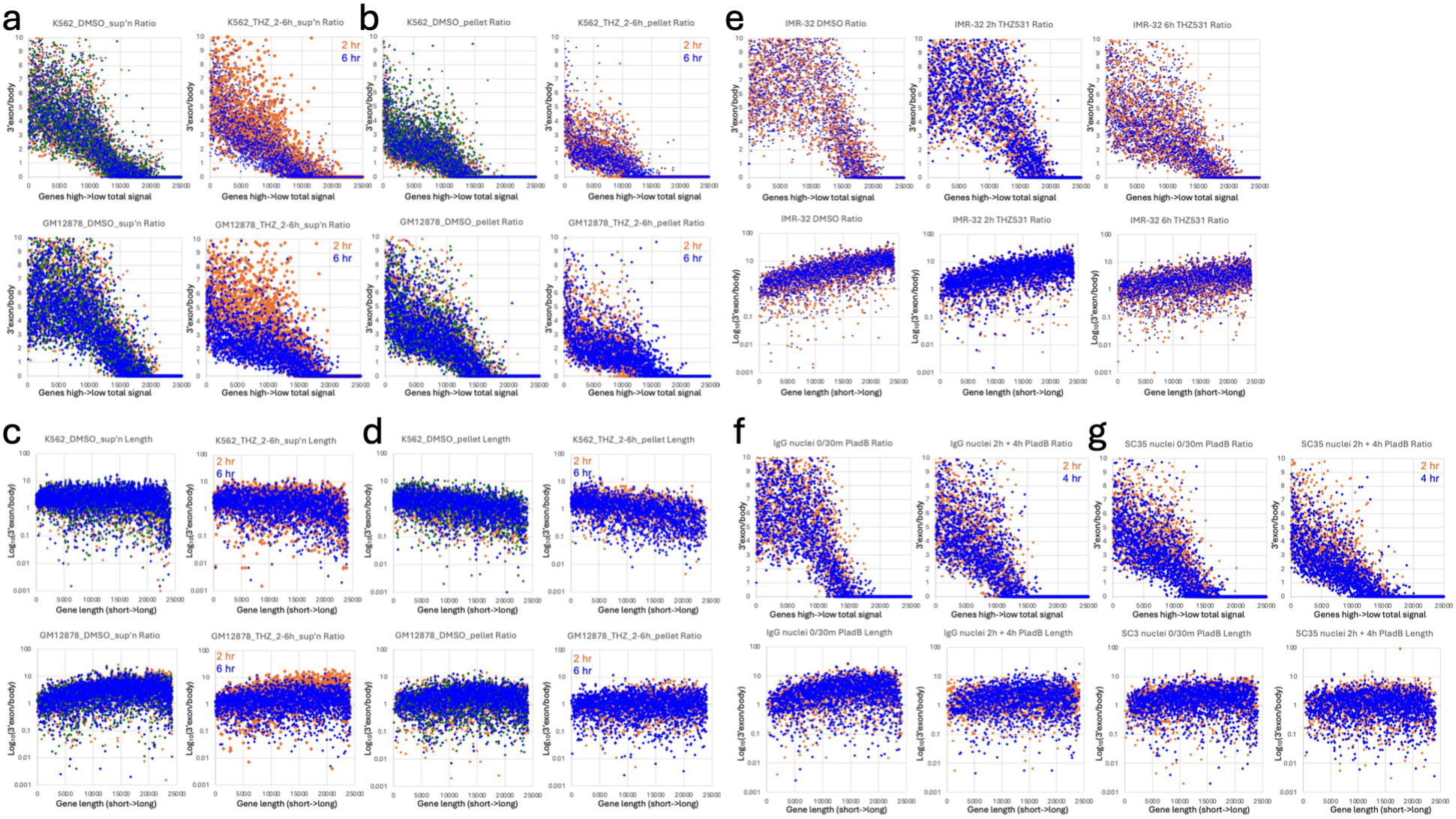
: Transcription-dependence of PCPA. a-d) K562 (top) and GM12878 (bottom) cells were incubated in DMSO (left) or THZ531 (right) for 2 hr or 6 hr then harvested for whole-cell RT&Tag and split into supernatant (a, c) or pellet (b, d) for amplification and sequencing. Scatterplots show the ratio of 3’-exon to gene body signal with genes rank-ordered on the x-axis according to (a-b) decreasing total signal and **(c-d)** log-ratio of increasing gene length. Points represent the median of successive 10-gene bins of 3 replicates for DMSO and 2 merged replicates for each of the THZ531 time points. **e)** Quant-seq 3’-end sequencing data from Krajewska et al. 2019 showing replicate pairs for IMR-32 cells incubated with DMSO (left), THZ531 for 2 hr (middle) or 6 hr (right), where the 3’-exon:gene-body signal ratio is shown at the top, where genes are rank-ordered by total signal, and log-ratio at the bottom, where genes are rank-ordered by increasing length**. f-g)** Same as (e) except for RT&Tag data (GEO: GSM8398401-8) for K562 cells after treatment with the splicing inhibitor PladB, using an IgG antibody (f) or an SC35 antibody (g).

## Notes

### Funding

- Howard Hughes Medical Institute: Henikoff

